# Precise multiplex genome editing and master cell banking for the generation of allogeneic CAR T-cell therapies

**DOI:** 10.64898/2026.12.01.770635

**Authors:** Tanya Hundal, Yan Luo, Yaqing Qie, Shaohua Guo, Binyan Zhao, Ying Li, Madiha Iqbal, Talha Badar, Hemant S. Murthy, Julio C. Chavez, Mohamed A. Kharfan-Dabaja, Hong Qin

**Affiliations:** Regenerative Immunotherapy and CAR-T Translational Research Program, Mayo Clinic, Jacksonville, FL, USA; Department of Cancer Biology, Mayo Clinic, Jacksonville, FL, USA; Department of Quantitative Health Sciences, Mayo Clinic, Jacksonville, FL, USA; Division of Hematology and Medical Oncology, Department of Internal Medicine, Mayo Clinic, Jacksonville, FL, USA; Marrow Transplantation and Cellular Therapy Program, Mayo Clinic, Jacksonville, FL, USA; Department of Immunology, Mayo Clinic, Rochester, MN, USA

**Author notes:** Co-corresponding authors: **Co-correspondence should be addressed to:** Yan Luo, MD, PhD, Assistant Professor, Department of Cancer Biology, Regenerative Immunotherapy & CAR-T Translational Research Program Mayo Clinic Florida, Hong Qin, MD, PhD, Associate Professor of Medicine, Division of Hematology/Oncology, Regenerative Immunotherapy & CAR-T Translational Research Program Mayo Clinic Florida, 4500 San Pablo Rd S, Jacksonville, FL 32224. These authors contributed equally to this work (Tanya Hundal, Yan Luo).

**Keywords:** CRISPR/Cas enabled DNA editing, chimeric antigen receptor T-cell (CAR T), allogeneic CAR T cell therapy, graft-versus-host disease (GVHD), host T-cell allorecognition, master cell banking (MCB)

## Abstract

Allogeneic chimeric antigen receptor (CAR) T-cell therapy offers a readily available, off-the-shelf approach to cellular immunotherapy. However, its broader translation requires precise multiplex genome editing to reduce alloreactivity and immunogenicity, together with scalable manufacturing strategies. Here, we developed an AsCas12a Ultra-based strategy to simultaneously disrupt *TRBC*, *B2M*, and *CIITA*, generating allogeneic T cells with reduced T-cell receptor (TCR) and HLA expression. Multiplex editing achieved efficient target disruption with limited detectable genomic off-target activity, while *B2M* gene disruption reduced host immune recognition in vitro. The resulting cells retained robust CAR T-cell function, with antigen-specific cytotoxicity in vitro, and potent antitumor activity in vivo without observed graft-versus-host disease (GVHD). Consistent with our previous findings, *TRBC*, *B2M*, and *CIITA* editing preserved a distinct CD3+/TCR- population that was associated with durable antitumor activity following tumor rechallenge. To facilitate the generation of allogeneic CAR T-cell products, we established a cryopreservable master cell bank of multiplex-edited T cells that can serve as a readily available, standardized starting material for subsequent engineering with different CAR constructs. Banked cells were successfully manufactured into BAFF-R- and CD19-directed CAR T-cell products that maintained the intended edited phenotype and demonstrated durable antitumor activity comparable to conventionally manufactured products, without observed GVHD. Together, these findings establish a precise multiplex genome-editing and master cell banking platform that reduces allogeneic immune recognition and enables a standardized, readily accessible starting material for the generation of off-the-shelf CAR T-cell products.

## Introduction

Chimeric antigen receptor (CAR) T-cell therapy has demonstrated substantial clinical efficacy, particularly in hematologic malignancies. However, insufficient T-cell numbers or impaired T-cell fitness in heavily pretreated patients can limit autologous CAR T-cell manufacturing and prevent some patients from receiving treatment. Allogeneic CAR T cells offer an alternative source for off-the-shelf therapy, but the use of healthy donor-derived CAR T introduces bidirectional immune barriers: endogenous donor T-cell receptors (TCRs) can recognize host tissues and cause graft-versus-host disease (GVHD), whereas host immune responses can reject the infused cells and limit therapeutic efficacy.^1,2,3^ Previously, we demonstrated that selective disruption of the TCR β constant region (*TRBC*) generates a CD3+/TCR- containing allogeneic CAR T-cell population that retains antitumor activity without inducing overt GVHD in vivo.^4,5^ Although this strategy addresses GVHD, TCR disruption alone does not prevent host T-cell recognition of donor cells. Additional disruption of beta-2-microglobulin (*B2M*) and class II major histocompatibility complex transactivator (*CIITA*), offers a strategy to reduce human leukocyte antigen (HLA) class I- and class II-mediated host allogeneic recognition, respectively.^6,7,8,9,10,11^

Simultaneous disruption of *TRBC*, *B2M*, and *CIITA* provides a framework for addressing both immune barriers but requires efficient multiplex editing with well-characterized genomic specificity. CRISPR/Cas nucleases enable multiplex genome engineering, off-target mutagenesis remains a concern for clinical translation,^12,13,14^ including reported off-target activity associated with SpCas9-mediated TCR gene editing in clinical applications.^15^ AsCas12a Ultra has demonstrated high on-target editing efficiency with limited off-target activity in single-locus applications,^16,17,18^ but whether this specificity is maintained during simultaneous multiplex editing in primary human T cells remains insufficiently characterized. We therefore evaluated on-target repair outcomes and genome-wide off-target signals associated following AsCas12a Ultra-mediated triple editing, together with the functional activity and host T-cell recognition of the resulting cells.

A complementary challenge is establishing a manufacturing strategy that separates donor-cell engineering from antigen-specific CAR T-cell production. Current healthy donor-derived allogeneic workflows typically involve T-cell activation, CAR introduction, genome editing, expansion, and, where required, depletion of residual TCR-positive cells, followed by cryopreservation of the finished product.^19,20^ Although a single manufacturing campaign can generate doses for multiple recipients, the resulting inventory is committed to a particular CAR construct.^21^ Consequently, production of a differently targeted product generally requires another engineering campaign rather than reuse of a common, edited cellular intermediate. Establishing a cryopreserved master cell bank (MCB) before CAR introduction could separate these stages, allowing edited T cells to be prepared in advance and subsequently engineered with different CAR constructs. Edited induced pluripotent stem cell-derived platforms also offer banking opportunities but require additional control of genomic stability, residual pluripotent cells, and T-lineage differentiation.^22,23,24,25,26^ Banking multiplex-edited primary human T cells offers an alternative; however, whether these cells retain the post-thaw expansion capacity, edited phenotype, and functional competence required for downstream production of distinct CAR T-cell products remains insufficiently established.

Building on our previous work, we hypothesized that AsCas12a Ultra-mediated disruption of *TRBC*, *B2M*, and *CIITA* would reduce host T-cell recognition while preserving the functional durability of CD3+/TCR- allogeneic CAR T cells and enabling their banking before CAR introduction. Here, we characterize on-target repair outcomes and detectable off-target signals following triple editing and demonstrate reduced allogeneic T-cell recognition in vitro. We further show that multiplex-edited CAR T cells retaining the CD3+/TCR- subpopulation exhibit durable antitumor activity following tumor rechallenge without overt GVHD. Finally, we establish a cryopreserved MCB of multiplex-edited primary T cells that supports the generation of functional BAFF-R- and CD19-directed allogeneic CAR T-cell products with sustained in vivo antitumor activity and no overt GVHD. This approach separates multiplex editing from downstream CAR-specific manufacturing, enabling multiple CAR T-cell products to be generated from a common edited cell bank.

## Results

### Multiplex genome editing efficiently generates allogeneic T cells with high genomic specificity profile

Efficient multiplex genome editing with limited unintended genomic alterations is essential for the development of allogeneic T cell therapies. We first evaluated simultaneous disruption of *TRBC*, *B2M*, and *CIITA* in primary human T cells using AsCas12a-Ultra platform. Multiplex editing resulted in near-complete loss of surface TCR and β_2_M expression and a markedly reduced HLA-D(R/Q/P) expression compared with unedited cells (**Figure 1A**). Consistent with these phenotypic changes, targeted sequencing demonstrated high on-target editing efficiencies, with indel frequencies of 99% at *TRBC1/2*, 95% at *B2M*, and 90% at *CIITA* across three independent healthy donors (**Figure 1B**). The characteristic CD3+/TCR- subpopulation previously identified following *TRBC* editing was preserved after multiplex *TRBC*, *B2M*, and *CIITA* editing, representing ∼9-16% of edited T cells (**Figure S1A**).^4^

**Figure 1:**
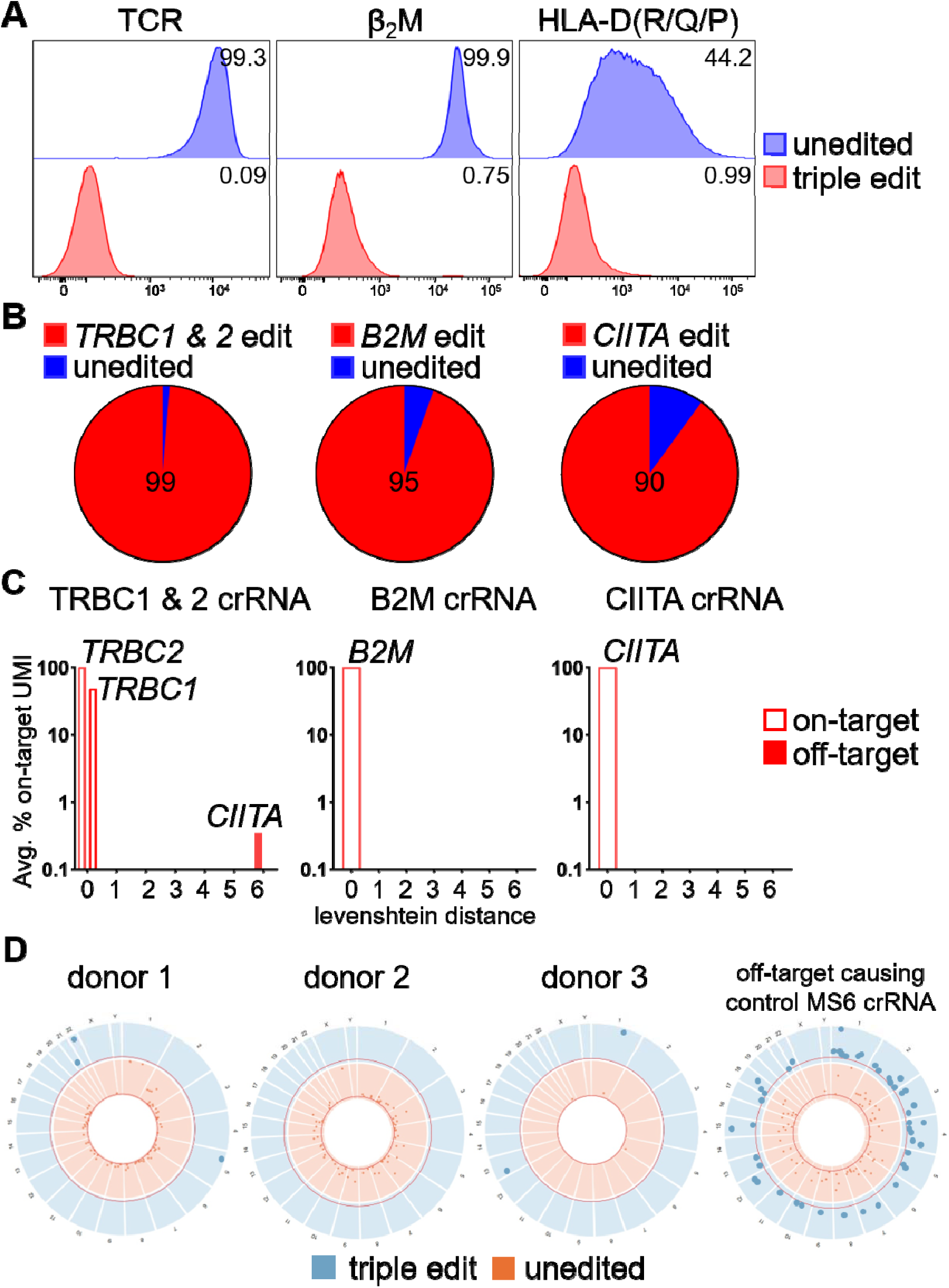
Efficient multiplex editing of allogeneic T cells with limited detectable off-target signals. (A) Representative flow cytometry histograms showing loss of surface expression of TCR, β_2_M, and HLA-D(R/Q/P) in primary human T cells following multiplex editing by ribonucleoprotein (RNP) electroporation. Cells were gated on viable singlets. Numbers indicate the percentage of cells positive for each marker. (B) Quantification of insertion and deletion (indel) frequencies at *TRBC1*, *TRBC2*, *B2M*, and *CIITA* loci by amplicon sequencing (n = 3 independent healthy donors). (C) UNCOVERseq analysis of editing-associated sites for crRNAs targeting *TRBC1/TRBC2*, *B2M*, and *CIITA*. Bars show mean UMI counts at the indicated sites, normalized to the corresponding on-target reference count and expressed as percentages (n = 3 independent healthy donors). Gene annotations identify the indicated sites. The x-axis shows the sequence distance reported by the analysis, and the y-axis is logarithmic. Levenshtein distance represents the minimum edit operations (substitutions, insertions, deletions) relative to the on-target protospacer sequence (distance = 0 indicates an exact sequence match). (D) Circos plots displaying the off-target editing of three crRNAs across the total genome (teal) versus matched unedited donor genome background (orange). Each plot represents a different biological replicate. A promiscuous control crRNA designed against MS6 was deployed as off-targeting positive control. Putative intronic and intergenic off-targets have been listed in **Supplemental Figure S1**.

We next assessed the genomic specificity of multiplex editing. Genome-wide off-target analysis showed that cleavage signals associated with the TRBC1/2-, B2M-, and CIITA-targeting CRISPR RNAs (crRNAs) were predominantly localized to their intended target sites, with little detectable activity at sequences with increasing divergence from the corresponding on-target sites (**Figure 1C**). A low-frequency (0.3% UMI) candidate off-target signal was detected for the TRBC-targeting crRNAs at a sequence associated with *CIITA* in a single donor, whereas no prominent off-target signals were detected for the B2M- or CIITA-targeting crRNAs. Significant sequence divergence between canonical *TRBC* target sequence and putative off-target on *CIITA* was noted (**Figure S1B**). In contrast, the promiscuous MS6-targeting crRNA used as a positive control generated substantially broader off-target activity, confirming the sensitivity of the analysis.

Genome-wide analysis across three independent donors further revealed similar overall genomic profiles between multiplex-edited and donor-matched unedited T cells, without the widespread genomic alterations observed with the promiscuous positive-control crRNA (**Figure 1D**). Donor-nonrepetitive genomic off-targets of intronic and intergenic nature were noted (**Figure S1C**).

On-target structural variations (SVs) also contribute to off-target potential, particularly SpCas9 has been reported to cause unintended SVs specifically in TCR loci.^27^ Conversely, site-specific AsCas12a Ultra mitigates large SVs near on-target sites.^28^ Majority of DNA breaks that were generated by crRNAs, largely comprised of small indels (<20 bp) in proximity to the on-target loci and no large SVs (>100 bp) were detected (**Figure S1D**). Together, these results demonstrate that simultaneous *TRBC*, *B2M*, and *CIITA* disruption on AsCas12a-Ultra platform achieves high editing efficiency while maintaining a favorable genomic specificity profile.

### Multiplex genome editing generates defined repair outcomes and reduces allogeneic T-cell recognition

We next characterized the on-target repair outcomes generated by *TRBC*, *B2M*, and *CIITA* gene editing. High-throughput amplicon sequencing revealed recurrent indel patterns at each target locus, with a limited number of repair alleles accounting for a substantial proportion of edited reads (**Figure 2A-C**). At *TRBC1/2*, *B2M*, and *CIITA* loci, several of the most abundant alleles contained deletions consistent with microhomology-mediated end joining (MMEJ), whereas other recurrent alleles were consistent with non-homologous end joining (NHEJ). These findings indicate that multiplex editing produces reproducible, predictable locus-specific repair outcomes rather than a broadly heterogeneous distribution of indels.

**Figure 2:**
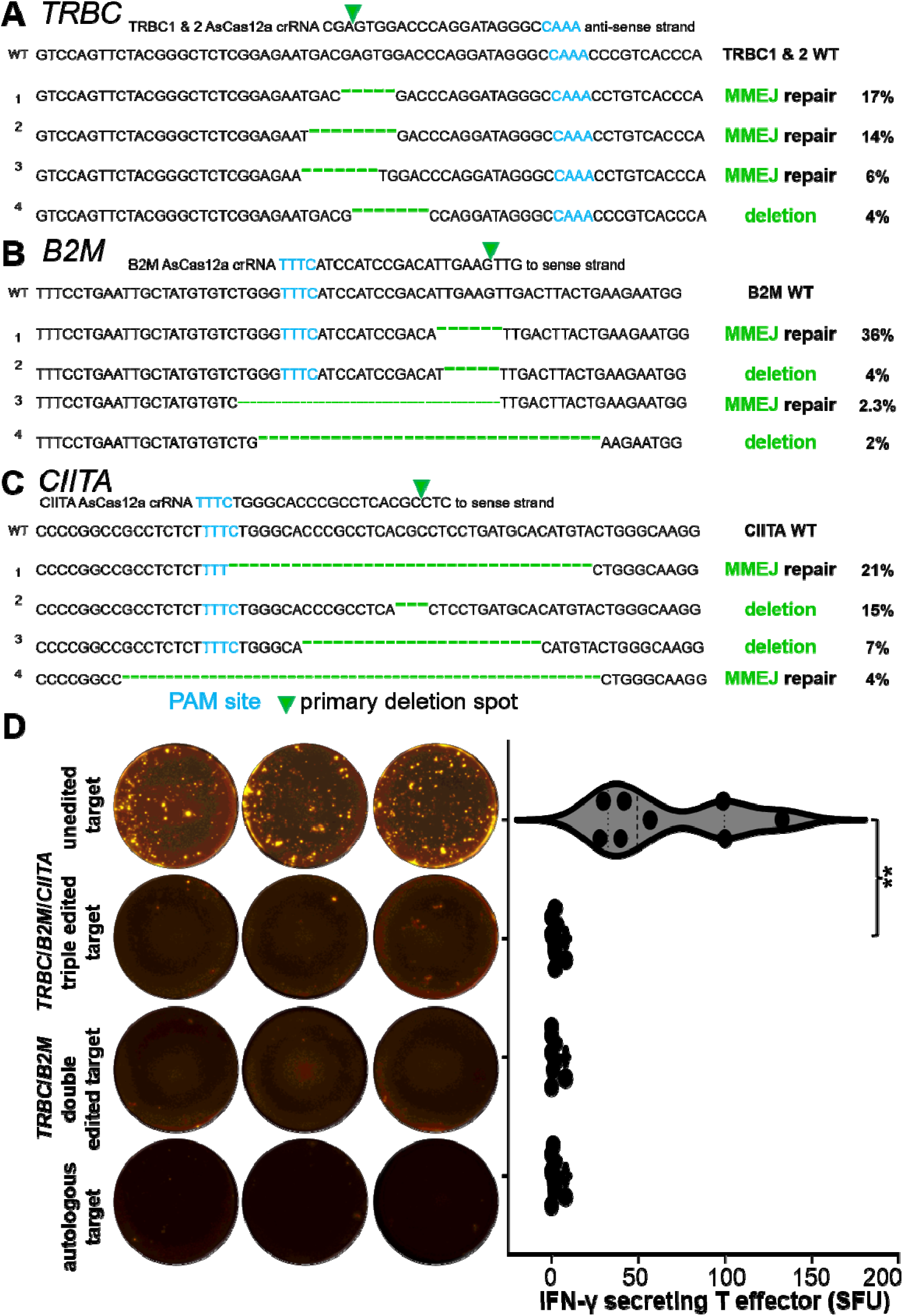
Repair signatures and reduced alloreactivity following multiplex AsCas12a Ultra editing. (A-C) High-throughput amplicon sequencing showing the four most frequent indel alleles at the (A) *TRBC1/2*, (B) *B2M*, and (C) *CIITA* target loci in primary human T cells. The crRNA protospacer sequence and orientation (sense or antisense) are shown above the wild-type (WT) genomic sequence. Green dashes indicate deleted nucleotides; inverted green triangles indicate primary double-strand break sites; blue letters indicate 5’-TTTV protospacer-adjacent motifs (PAM). Percentages indicate allele frequencies among edited reads. Deletion patterns are annotated as consistent with microhomology-mediated end joining (MMEJ) or non-homologous end joining (NHEJ). (D) Representative IFN-γ ELISpot images (left) and quantification (right) of alloreactive effector T-cell responses following coculture with unedited, triple-edited (*TRBC*/*B2M*/*CIITA*), or double-edited (*TRBC/B2M*) allogeneic target cells. Donor-matched autologous targets served as negative controls. Data comprises eight technical replicates across three independent experiments; violin plots show the median and interquartile range. SFU, spot-forming units. Statistical significance was assessed using an unpaired, two-tailed Welch’s t-test; **P < 0.01.

To determine the functional impact of multiplex editing on allogeneic recognition, alloreactive responder T cells were generated by stimulation with irradiated allogeneic PBMCs, with donor-matched autologous stimulation serving as a control (**Figure S2A**). Flow-cytometric analysis confirmed efficient TCR, β_2_M and HLA-D(R/Q/P) disruption in both edited target populations, with comparable proliferation and viability maintained following multiplex editing (**Figure S2B-C**). Representative ELISpot images showed robust IFN-γ responses to unedited allogeneic targets, whereas markedly fewer spots were observed in response to both *TRBC*/*B2M*/*CIITA* triple-edited and *TRBC/B2M* double-edited targets, approaching the low background response to donor-matched autologous targets (**Figure 2D**, left). Quantification across three independent experiments confirmed significantly reduced IFN-γ spot-forming units in response to both edited target populations compared with unedited allogeneic targets, with no significant difference between the triple- and double-edited groups (**Figure 2D**, right). Thus, multiplex editing substantially reduces allogeneic T-cell recognition, with *TRBC/B2M* double editing producing a reduction comparable to that observed with *TRBC*/*B2M*/*CIITA* triple edit under these assay conditions.

### Multiplex-edited allogeneic CAR T cells retain antigen-specific antitumor activity in vitro

We previously established that *TRBC* editing generates functional allogeneic CAR T cells while preserving CAR expression and antitumor activity.^4^ In this study we further determine whether additional disruption of *B2M* and *CIITA* altered the identity or functional potency of the resulting triple-edited BAFF-R CAR T cells. Flow-cytometric analysis showed that triple-edited BAFF-R CAR T cells generated with our TRBC crRNA, which targets a specific region on *TRBC1/2* locus (referred here as allogeneic BAFF-R CAR T), retained CAR expression while exhibiting loss of surface TCR and preservation of a distinct CD3+/TCR- population (**Figure 3A**). By contrast, triple-edited cells generated using TRBC crRNA which targets outside the specific region on *TRBC1/2* loci (referred to as allogeneic BAFF-R DN CAR T), showed near-complete loss of both surface CD3 and TCR (**Figure 3A**), which is consistent with the phenotype generally observed by other groups,^29,30^ while maintaining comparable CAR expression (**Figure 3A**). Effective *B2M* and *CIITA* disruption was observed in both types of allogeneic CAR T-cell samples, which exhibited significant loss of surface expression of β_2_M and markedly reduced HLA-D(R/Q/P) expression relative to their respective controls (**Figure S3**). Together, these phenotypic analyses demonstrate that multiplex editing efficiently disrupted the intended targets without compromising CAR expression.

**Figure 3:**
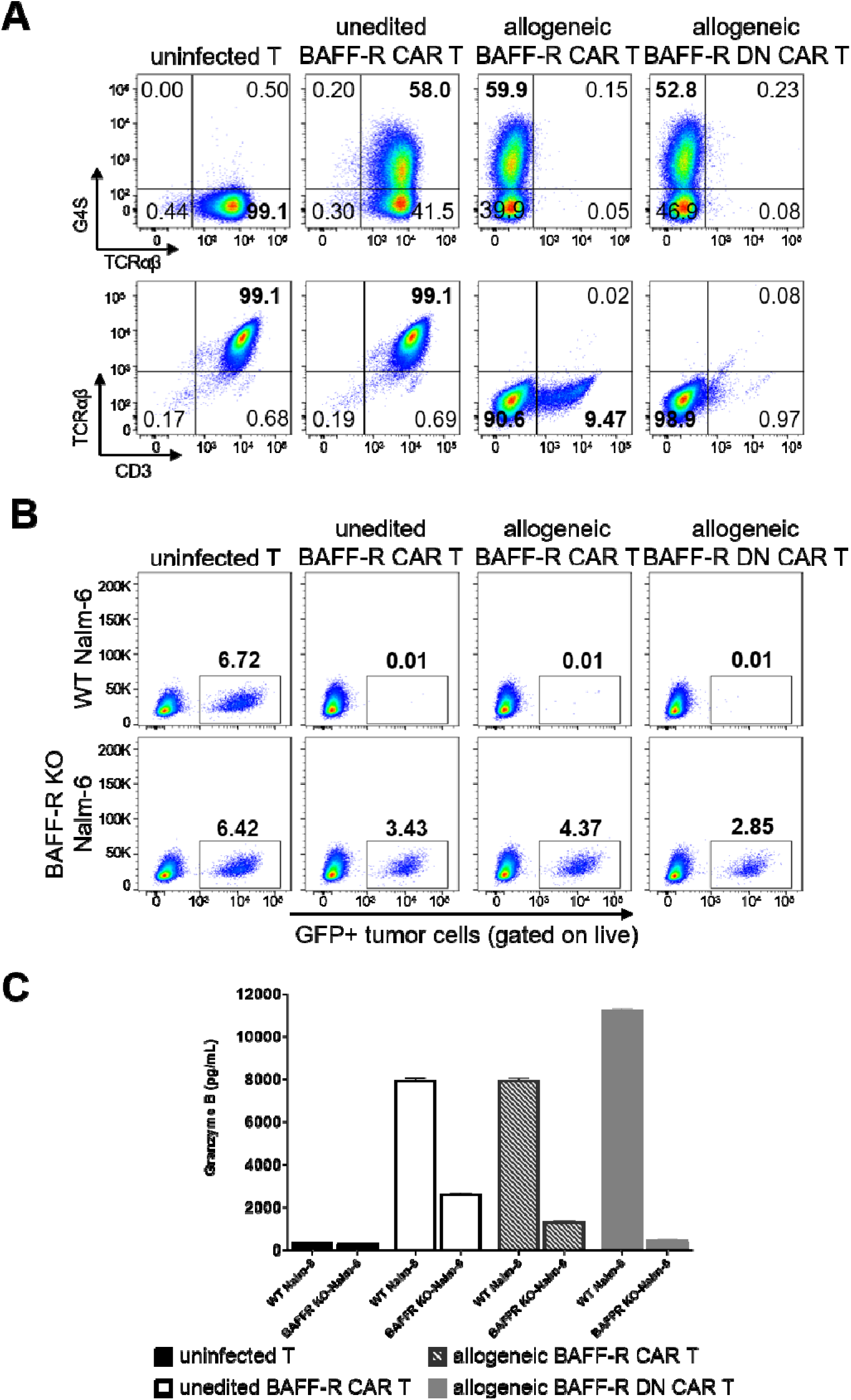
In vitro antigen-specific cytotoxicity of multiplex-edited allogeneic CAR T cells. (A) Representative flow cytometric analysis of TCR and CD3 expression and G4S staining in the two multiplex-edited allogeneic BAFF-R CAR T-cell products. Uninfected T cells and unedited BAFF-R CAR T cells served as controls. CAR expression was assessed by G4S staining. (B) Percent cytotoxicity of BAFF-R CAR T cells against GFP-expressing wild-type (WT) Nalm-6 cells, measured using a direct killing assay. Uninfected T cells and BAFF-R knockout (KO) Nalm-6 target cells used as negative controls. (C) Granzyme B concentrations in coculture supernatants measured by ELISA following incubation of the indicated T-cell products with WT or BAFF-R KO Nalm-6 cells. Data represents technical triplicates from one donor, representative of three independent donor experiments.

We next assessed whether multiplex editing affected antigen-specific antitumor function using wild-type or BAFF-R-knockout Nalm-6 target cells. Both types of allogeneic BAFF-R CAR T cells nearly eliminated wild-type Nalm-6 cells, with activity comparable to that of unedited BAFF-R CAR T cells (**Figure 3B**). In contrast, substantially higher residual tumor-cell fractions were observed following coculture with BAFF-R-knockout Nalm-6 cells, confirming the antigen-specific cytotoxicity of the triple-edited allogeneic CAR T cells. Consistently, in response to wild-type Nalm-6 cells, both allogeneic CAR T cells elicited robust granzyme B secretion, whereas CAR T-cell responses to BAFF-R-knockout Nalm-6 cells were markedly reduced and remained minimal in the absence of target cells (**Figure 3C**). Collectively, these findings demonstrate that multiplex editing preserves CAR expression and antigen-specific antitumor function despite the distinct CD3 and TCR surface phenotypes conferred by the two TRBC-targeting strategies.

### Multiplex-edited allogeneic CAR T cells sustain antitumor activity without overt GVHD in vivo

Having confirmed antigen-specific cytotoxicity in vitro, we next evaluated the antitumor activity and GVHD potential of multiplex-edited allogeneic BAFF-R CAR T cells in vivo. Nalm-6-bearing mice received unedited BAFF-R CAR T cells, allogeneic BAFF-R CAR T cells, or allogeneic BAFF-R DN CAR T cells, with PBS and uninfected T cells serving as controls. Bioluminescence imaging revealed rapid tumor progression in control animals, whereas all three CAR T-cell treatment groups showed robust tumor regression (**Figure 4A**). Tumor control was comparable across all three CAR T-cell treatment groups before the onset of overt GVHD in the unedited group, supporting preservation of in vivo antitumor activity following *TRBC*/*B2M*/*CIITA* multiplex editing.

**Figure 4:**
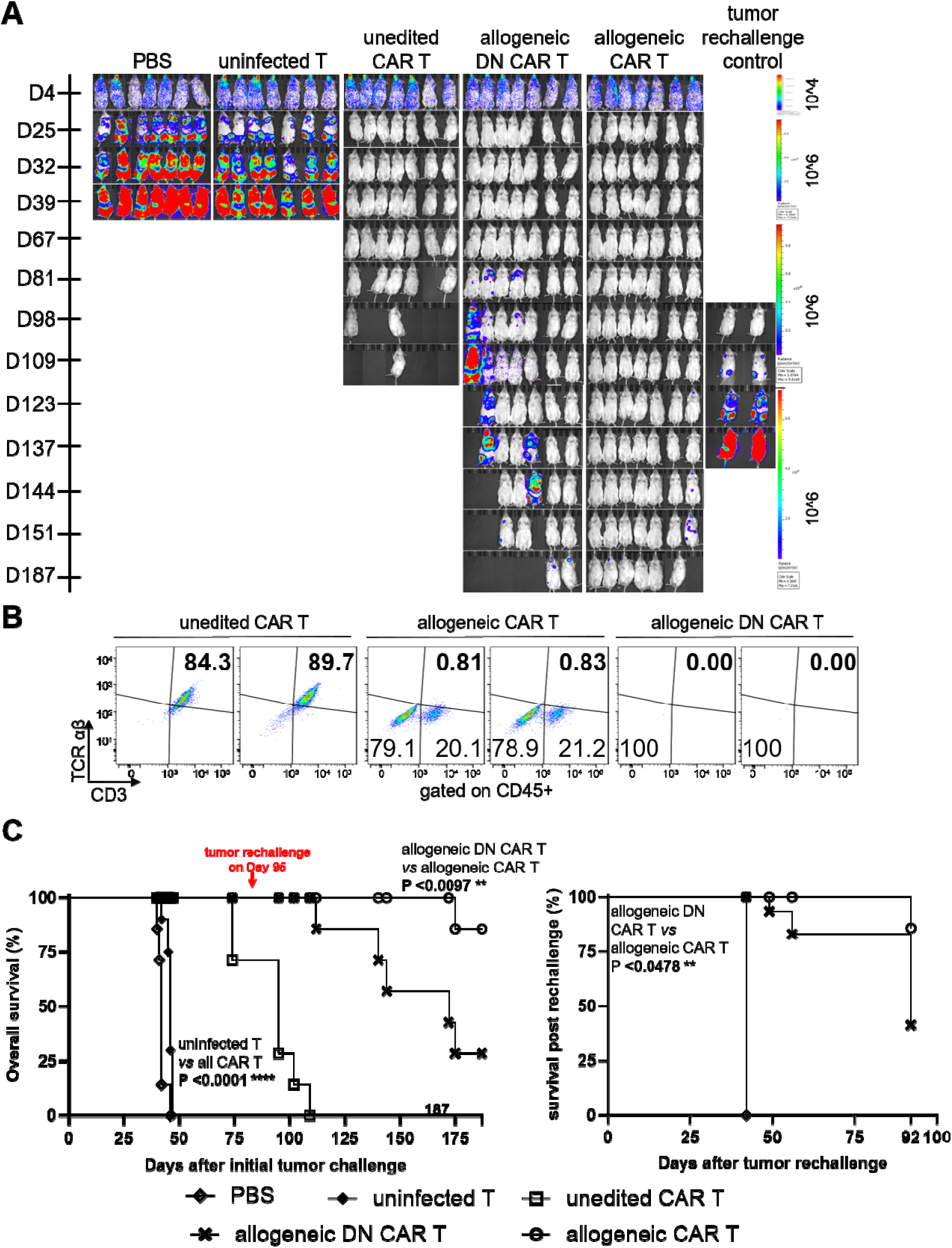
In vivo antitumor activity of multiplex-edited allogeneic CAR T cells without observed GVHD. (A) Serial bioluminescence imaging of systemic Nalm-6 burden in NSG mice (n = 7 mice per group). Mice were inoculated with 2.5 × 10⁵ Nalm-6 cells on day 1, randomized on day 4, and treated on day 5 with PBS or 5.0 × 10⁷ uninfected T cells, unedited CAR T cells, triple-gene-edited allogeneic BAFF-R CAR T cells, or triple-gene-edited DN allogeneic CAR T cells. To assess the durability of tumor control, tumor-free mice in the two allogeneic CAR T-cell groups were rechallenged with 2.5 × 10⁵ Nalm-6 cells on day 95. Two additional mice served as controls to monitor tumor progression. Radiance scale bars are displayed at right (photons/s/cm²/sr). (B) Representative flow cytometric analysis of splenocytes harvested at the respective experimental endpoints: when mice became moribund in the unedited CAR T-cell group or at study termination (day 187) in the two allogeneic CAR T-cell groups. TCR and CD3 expressions were assessed after sequential gating on singlets, viable cells, and human CD45-positive cells. Two representative mice are shown per group. Numbers indicate the percentages of events within the indicated gates. (C) Kaplan-Meier survival curves following initial tumor inoculation (left; n = 7 mice per group) and tumor rechallenge (right; tumor-free mice from the two allogeneic CAR T-cell groups and the two additional control mice). For the rechallenge analysis, the day of rechallenge was designated day 0. Survival differences were assessed using the log-rank (Mantel-Cox) test.

Despite comparable antitumor effects, subsequent GVHD outcomes differed between the unedited and triple-edited groups. Mice receiving unedited CAR T cells developed GVHD and required euthanasia upon reaching predefined humane endpoints, whereas mice receiving either allogeneic CAR T product exhibited no overt signs of GVHD throughout prolonged follow-up (**Figure S4A**). Flow cytometric analysis of splenic T cells collected at the respective experimental endpoints detected surface TCR expression in the unedited group but not in either triple-edited group (**Figure 4B**).

These differences in GVHD outcomes were accompanied by prolonged overall survival in both allogeneic CAR T groups relative to the unedited group, in which GVHD limited survival despite effective initial tumor control (**Figure 4C**, left). To further assess the durability of antitumor protection, surviving tumor-free mice in the two allogeneic CAR T groups underwent tumor rechallenge on day 95 after the initial tumor challenge. Post-rechallenge survival was analyzed separately, with the day of rechallenge designated as day 0. Long-term survivors were observed in both groups, with a higher observed survival proportion in the allogeneic BAFF-R CAR T-cell group than in the allogeneic BAFF-R DN CAR T group (**Figure 4C**, right).

To determine whether CAR T cells remained detectable at the respective experimental endpoints, we analyzed splenic cells by flow cytometry. Residual CAR T cells were detected in two of seven mice receiving allogeneic BAFF-R CAR T cells but were undetectable in mice receiving the allogeneic DN product (**Figure S4B-C**). Immunohistochemical analysis additionally identified CD3-positive and CD4-positive cells in the liver, lung, and kidney tissues of mice receiving allogeneic BAFF-R CAR T cells, but not in those receiving the allogeneic DN CAR T cells. CD8-positive cells were undetectable in the examined tissues from either group (**Figure S4D**).

Together, these findings support sustained antitumor activity without explicit GVHD following treatment with multiplex-edited allogeneic BAFF-R CAR T cells, with long-term survivors observed after tumor rechallenge. Endpoint analyses further demonstrated residual CAR T cells in a subset of mice receiving the allogeneic BAFF-R CAR T-cell product.

### Establishment of a gene-edited T-cell master cell bank for downstream allogeneic CAR T manufacturing

To provide an off-the-shelf source of allogeneic T cells for subsequent CAR T-cell generation, we established a master cell bank (MCB) of allogeneic T cells. Unlike direct manufacturing, in which gene editing is followed by CAR transduction and expansion, the MCB-based approach banks allogeneic T-cell aliquots, which were subsequently thawed, transduced with the desired CAR construct, and expanded to generate antigen-specific allogeneic CAR T-cell products, separating preparation of the allogeneic starting material from CAR-specific manufacturing (**Figure 5A**).

**Figure 5:**
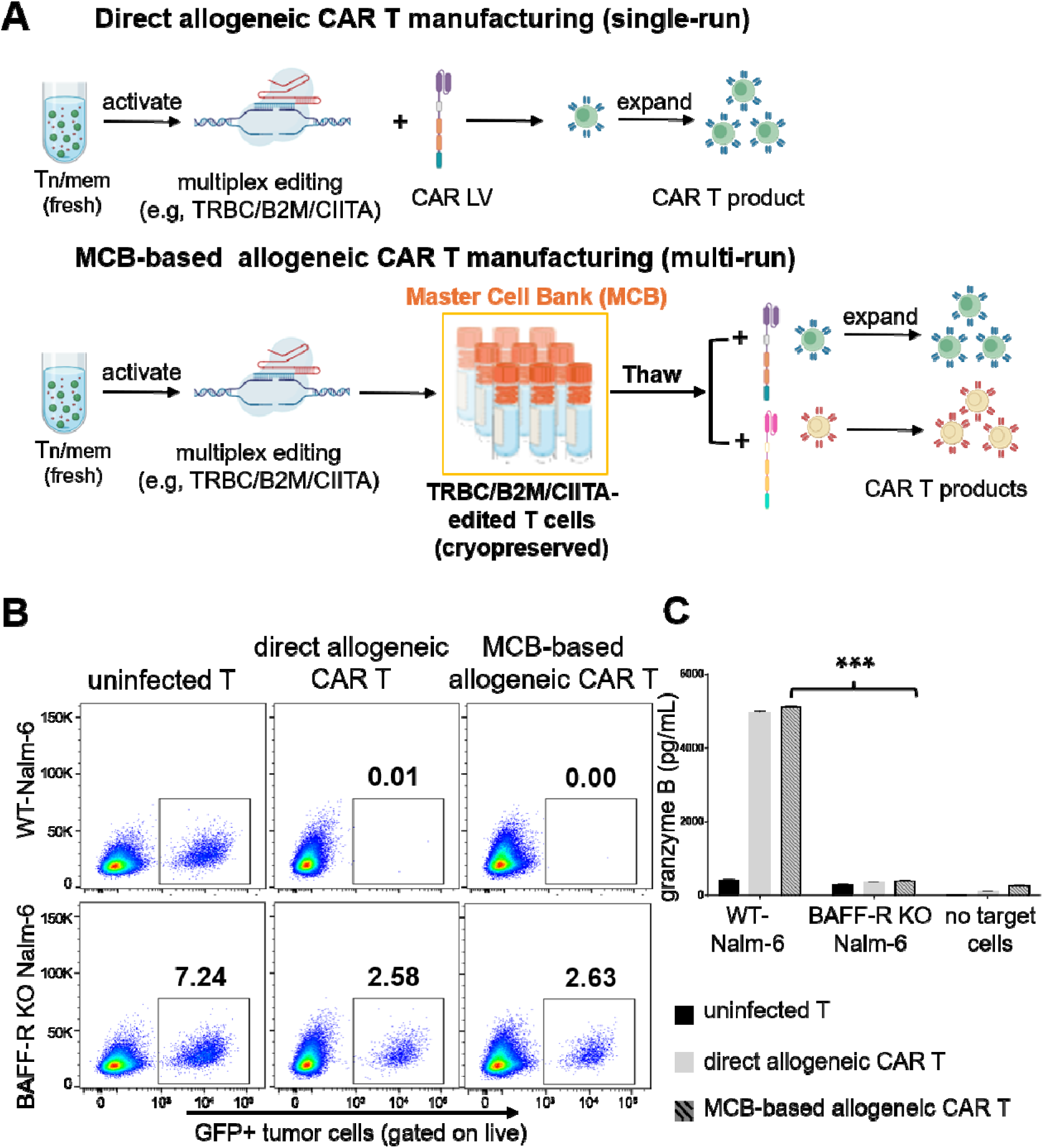
A master cell bank for allogeneic CAR T-cell manufacturing. (A) Schematic overview of direct (top)and master cell bank (MCB)–based(bottom) allogeneic CAR T-cell manufacturing. Schematic created with BioRender.com. (B) Representative flow cytometric analysis of residual viable tumor cells following coculture of GFP-expressing WT or BAFF-R KO Nalm-6 cells with uninfected T cells or directly manufactured or master cell bank (MCB)-based allogeneic CAR T cells. Tumor cells were identified by GFP expression within the viable-cell population. Numbers indicate the percentages of GFP-positive cells among viable cells. (C) Granzyme B concentrations in culture supernatants measured by ELISA following incubation of uninfected T cells or directly manufactured or MCB-based allogeneic CAR T cells with WT Nalm-6 cells, BAFF-R KO Nalm-6 cells, or no target cells. Data represents technical triplicates from one donor, representative of two independent donor experiments.

Using naïve and memory T cells (Tn/mem) from healthy donors, we generated allogeneic CAR T cells through direct and MCB-based manufacturing and compared their CAR expression, editing-associated phenotype, and expansion. Both approaches yielded CAR-expressing cells with markedly reduced surface TCR, β_2_M, and HLA-D(R/Q/P) expression relative to uninfected T-cell controls, while surface CD3 expression remained detectable in a subset of cells (**Figure S5A**). In representative flow cytometry plots, CAR-positive, TCR-negative cells constituted 49.4% of the directly manufactured product and 21.0% of the MCB-based product. Although the MCB-based product had a lower CAR-positive fraction, MCB-derived cultures exhibited greater fold expansion than directly manufactured cultures (**Figure S5B**).

We next compared the antigen-specific function of the two products. Both efficiently depleted wild-type Nalm-6 cells, leaving few residual viable GFP-positive tumor cells after coculture. Higher proportions of viable BAFF-R-knockout Nalm-6 cells remained following treatment with either product, supporting antigen-specific antitumor activity of these two products (**Figure 5B**). Consistent with these findings, both products released substantially more granzyme B upon coculture with wild-type Nalm-6 cells than with BAFF-R-knockout targets or in the absence of target cells (**Figure 5C**). Together, these results demonstrate the feasibility of generating functional, antigen-specific allogeneic CAR T cells from a cryopreserved bank of gene-edited T-cell starting material.

### MCB-based allogeneic BAFF-R and CD19 CAR T cells mediate sustained antitumor activity in vivo

To determine whether MCB-based allogeneic CAR T cells retain antitumor activity in vivo, we thawed MCB aliquots and transduced them with BAFF-R or CD19 CAR constructs. Both products demonstrated the expected editing-associated phenotypes and antigen-specific cytotoxicity in vitro before in vivo administration (**Figure S6**).

We then treated mice bearing Nalm-6 with either MCB-based CAR products, with PBS and uninfected T cells serving as controls. Bioluminescence imaging revealed progressive tumor development in control mice, whereas both MCB-based CAR T-cell products induced tumor regression and maintained tumor suppression through day 93 after tumor challenge (**Figure 6A**). All mice receiving either CAR T-cell product survived to the study endpoint, whereas no control mice survived beyond approximately day 47 (**Figure 6B**). No overt signs of GVHD were observed in either CAR T-cell treatment group during follow-up.

**Figure 6:**
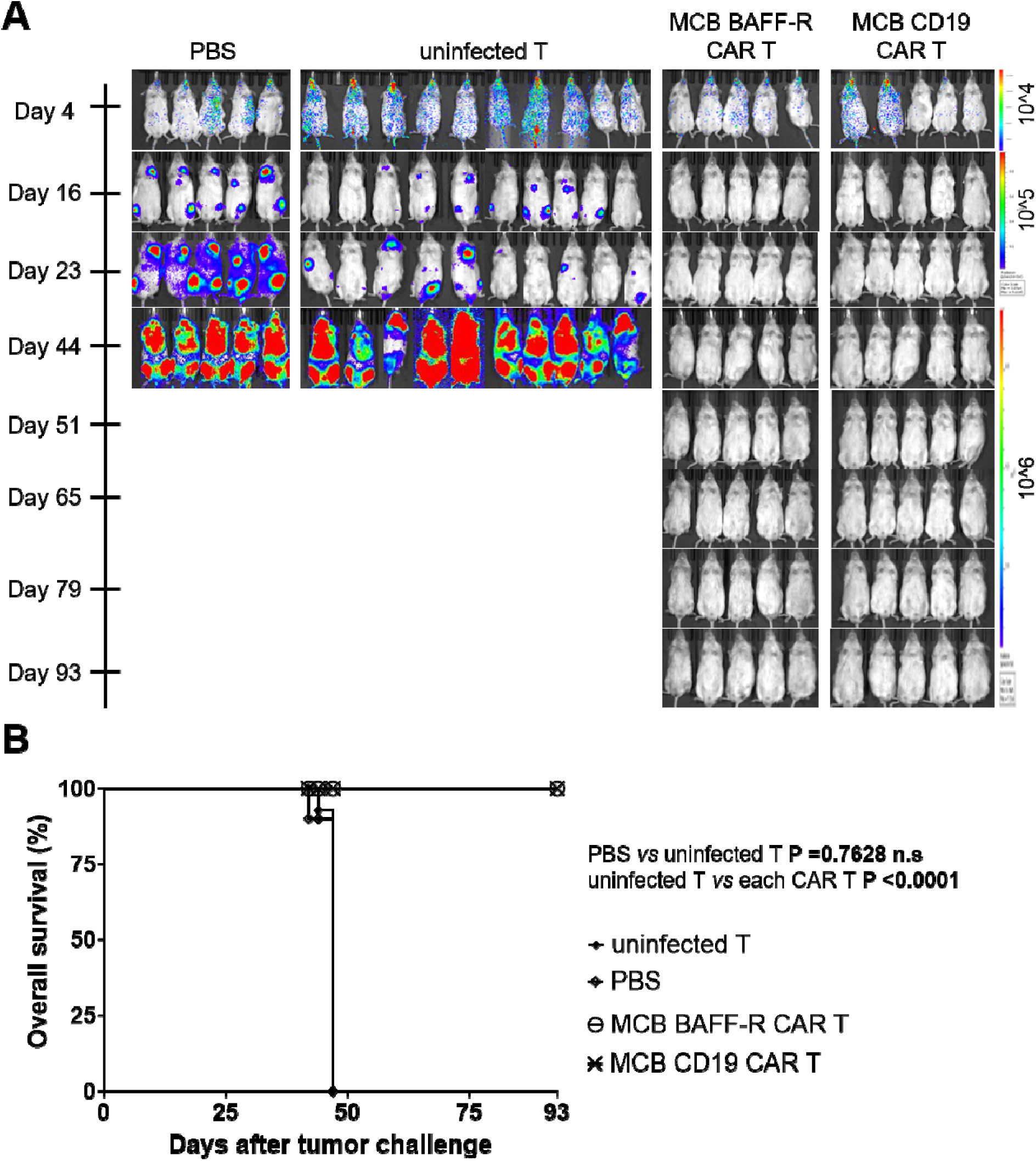
In vivo antitumor activity of MCB-based allogeneic BAFF-R and CD19 CAR T cells. (A) Serial bioluminescence imaging of Nalm-6–bearing NSG mice in the indicated treatment groups. Mice were intravenously inoculated with 2.5 × 10⁵ luciferase-expressing wild-type Nalm-6 cells on day 1, randomized into treatment groups on day 4, and administered PBS or a single intravenous dose of 5.0 × 10⁷ uninfected T cells, MCB-based BAFF-R CAR T cells, or MCB-based CD19 CAR T cells on day 5. Imaging was performed at the indicated time points. Radiance scale bars are displayed as photons/s/cm²/sr. (B) Kaplan-Meier overall survival curves for the indicated treatment groups. Survival differences were assessed using the log-rank (Mantel-Cox) test.

## Discussion

Off-the-shelf allogeneic CAR T-cell therapy offers a potential solution to insufficient T-cell yields, impaired T-cell fitness, and the manufacturing delays associated with autologous products. However, its broader clinical application has been constrained by alloreactivity, host immune recognition, genomic safety concerns, and manufacturing complexity. Here, we developed a modular platform that integrates precise multiplex genome editing with a cryopreservable master cell bank (MCB) of primary T cells from healthy donors. Simultaneous disruption of *TRBC*, *B2M* and *CIITA* reduced TCR and HLA expression while preserving antitumor activity without overt GVHD in the tested models. Banking the edited cells before CAR transduction further enabled the generation of allogeneic CAR T cells targeting different antigens from a shared starting material. By separating genome editing from antigen-specific CAR engineering, this strategy provides a flexible manufacturing framework to support the development of allogeneic CAR T-cell therapies.

Leveraging high on-target specificity of AsCas12a Ultra, we achieved efficient simultaneous disruption of the three target genes without compromising T-cell viability or expansion. The edited cells exhibited reproducible on-target repair profiles and limited detectable off-target activity at the evaluated sites. Functionally, IFN-γ ELISpot assays identified that β_2_M disruption as primary contributor to attenuation of host T-cell allorecognition under the tested conditions. These findings support the feasibility of generating multiplex-edited primary T cells while preserving the cellular fitness required for subsequent CAR engineering.

Our analysis extends previous characterization of AsCas12a Ultra in primary T cells, in which off-targeting potential of each crRNA was evaluated independently.^16^ Here, we demonstrate that delivering all crRNAs simultaneously in a one-pot reaction does not amplify off-target mutagenesis. Moreover, despite many allogeneic CAR T cell studies have largely targeted on *TRAC* locus, we characterized editing across the homologous *TRBC1/2* loci. To our knowledge, this provides the first preclinical evidence establishing both low off-target activity and predictable MMEJ-mediated on-target precision for AsCas12a Ultra during multi-locus editing in primary T cells.

Reduced host T-cell allorecognition could potentially lessen the need for intensified lymphodepletion, an important concern for patients with hematologic malignancies who may already have prior treatment-related cytopenias.^10^ This possibility requires clinical evaluation and must be balanced against other mechanisms of immune rejection. In particular, *B2M* disruption reduces HLA class I expression, but can increase susceptibility to host natural killer (NK) cell-mediated “missing-self” recognition.^31^ NK-cell responses were not evaluated in this study, and the platform did not incorporate additional NK-evasion engineering. Such strategies require careful assessment because NK-cells vary substantially in their expression of inhibitory receptors, including NKG2A, and a single ligand can involve both inhibitory and activating receptors. For example, HLA-E binds both inhibitory NKG2A and activating NKG2C, complicating its use as an NK-cell evasion strategy.^32,33^ The present work therefore establishes the editing and banking framework, while resistance to NK-cell-mediated rejection remains an important area for further development.

Triple-edited BAFF-R CAR T exhibited robust antitumor activity in vitro and in vivo without overt GVHD, even with retention of CD3+/TCR- subpopulation. Following tumor rechallenge, these cells achieved significantly prolonged tumor control than CD3-/TCR- DN CAR T cells. CD3 T-cells were detected in spleens of some animals 187 days after the initial tumor challenge, whereas sustained detection was not observed with the DN CAR T treated animals. Limited persistence has also been reported in clinical trials of allogeneic DN CAR T cells, with detection not extending beyond 60 days in those studies.^29,34^ These findings suggest that retention of the CD3+/TCR- fraction may contribute to durable antitumor responses, although its specific contribution requires further validation.

Previous banking approaches have included establishing master banks of cryopreserved, selected HLA-defined T-cell clones, without genetic modification.^35^ Generation of universal adapter-based CAR T cells from frozen primary T cells and the banking of finished allogeneic CAR T-cell products have also been attempted.^36^ Edited T-cell-derived induced pluripotent stem cell (T-iPSCs) platforms offer another renewable source,^37,38^ but require additional control of differentiation, lineage commitment, and residual pluripotent cells.^24,25^ Our approach differs by banking multiplex-edited primary T cells before CAR engineering, creating a common cellular intermediate from which products with different antigen specificities can subsequently be generated. This manufacturing breakpoint allows genome editing and CAR transduction to be performed in separate stages. Rather than shortening the entire production process, this strategy makes editing starting material available on demand for downstream CAR transduction. We demonstrated this flexibility by generation of functional BAFF-R- and CD19-directed products from banked cells, with sustained in vivo antitumor efficacy and no observed GVHD. The new manufacturing platform could support separate runs without repeating genome editing for each CAR construct and may improve production scheduling and inventory management. Its effects on manufacturing consistency, cost, and scalability will require dedicated evaluation.

Preserving post-thaw fitness is essential for the utility of this intermediate. Cryopreservation and post-thawing can impair T-cell expansion and function especially driven by repeated stimulation.^39^ In our workflow, CAR engineering proceeded without secondary CD3/CD28 restimulation after thawing, and prolonged cryopreservation did not compromise viability or expansion relative to directly manufactured allogeneic CAR T cells in our conditions. Although MCB-derived products showed a modest trend toward reduced viral transduction potency, the resulted CAR T cells retained antitumor activity and achieved comparable in vivo antitumor effects. These findings support the feasibility of separating editing from CAR engineering without losing functional properties needed for downstream product generation.

Together, this study established a multiplex genome-editing and master cell banking platform for generating distinct allogeneic CAR T-cell products from a shared, edited primary T-cell starting material. By separating genome editing from antigen-specific CAR engineering, this approach could facilitate clinical trial supply by allowing edited cells to be banked in advance and used for subsequent manufacturing runs as enrollment and product requirements evolve. Its compatibility with different CAR constructs further provides a practical foundation for evaluating distinct antigen-targeted therapies without repeating genome editing for each product. The activity of products retaining a CD3+/TCR- fraction also warrants investigation into whether subset enrichment or combination with bispecific T-cell engagers (BiTEs) provides additional benefit. Broader genomic assessment, evaluation of host immune rejection, and manufacturing-scale validation will be important next steps toward clinical translation.

## Materials and methods

A detailed materials list is included in **Table S1**.

### Cell lines and culturing conditions

Nalm-6 cells were obtained from the American Type Culture Collection (ATCC) and maintained in RPMI 1640 medium containing 10% fetal bovine serum (FBS). Luciferase-GFP expressing cells were generated (designated as WT-Nalm-6) as described previously.^40^ BAFF-R KO- or CD19-KO-Nalm-6 cells were generated using previously described methods.^41^ Established cell lines were routinely tested for mycoplasma.

### Tn/mem subset and Pan T-cell isolation from healthy donor blood samples

Peripheral blood mononuclear cells (PBMCs) from healthy donors were harvested from leukocyte reduction system (LRS) cones via leukapheresis at the Division of Transfusion Medicine, Mayo Clinic (Rochester, MN), following current regulatory requirements and as previously described.^42^ Mononuclear cells were separated by density gradient centrifugation using Ficoll-Paque according to standard protocols.^41^ Pan T cells were isolated in accordance with the manufacturer’s guidelines (Miltenyi Biotec). Tn/mem subset (CD14-CD127+) from PBMCs was isolated as previously described ^43^. T cells were maintained in complete T-cell culture medium consisting of X-VIVO 15^TM^ serum-free medium supplemented with 10% human AB serum, 50 U/mL recombinant human IL-2 (rh-IL-2), and 0.5 ng/mL recombinant human IL-15 (rh-IL-15).

### CRISPR/AsCas12a Ultra based multiplex gene editing

TCR disruption was achieved using AsCas12a-compatible crRNAs against shared sequences within exon 1 of both *TRBC1* and *TRBC2*. Two distinct target sites were selected: one for exclusively generating CD3-/TCR- DN T-cell phenotype (DN-*TRBC* crRNA: 5′-GGTGTGGGAGATCTCTGCTTC-3′) and another to generate additional CD3+/TCR- phenotype: 5′-GCCCTATCCTGGGTCCACTCG-3′.^4,5^ Additional crRNAs targeting exon 2 of *B2M* (5′-ATCCATCCGACATTGAAGTTG-3′) and exon 10 of *CIITA* (5′-TGGGCACCCGCCTCACGCCTC-3′) were employed for multiplexed gene editing.

RNP complexes were assembled using AsCas12a Ultra and synthetic crRNAs in 1:1.2 molar ratio respectively (4 µM final concentration) following manufacturer’s protocol (IDT). Electroporation was conducted in the presence of Cpf1 electroporation enhancer as described previously.^4^

### Allogeneic CAR T-cell generation

T cells were activated using anti-CD3/CD28 Dynabeads® for 72 hours before multiplex gene editing, followed by immediate CAR transduction with second-generation CD19 or BAFF-R CAR lentivirus using previous methodology.^41^ After 72 hours of culture, TCR+ fraction from edited CAR T cells was depleted following manufacturer’s instructions (StemCell). CAR T cells were expanded for additional eight days before testing.

### MCB-based allogeneic CAR T-cell generation

Isolated Tn/mem cells were activated with CD3/CD28 Dynabeads® for 48 hours. Activated T cells were gene edited and cultured for 72 hours. Residual TCR was depleted from triple-edited master cell bank (MCB) of T cells and frozen until needed. To demonstrate versatility of MCB, after the cells were thawed, MCB cells were then transduced using CAR lentivirus that either targeted CD19 or BAFF-R. CAR T cells were expanded for nine days before testing. We used humanized BAFF-R or murine-derived CD19 lentivirus manufactured in-house for transduction.

### Sample and library preparation for off- and on-target gene-editing signatures via UNCOVERseq

For putative off-target nomination, Tn/mem cells were activated for 72 hours and followed by dsODN tag incorporation (5’-TAAGCGGCGTAGGTAGCCGGACGAATGTCGGTCGTAGTT-3’) during multiplexed gene editing using manufacturer’s guidelines (IDT) as described.^44^ Briefly, 1 µM final concentration of dsODN and 4 µM final concentration of RNP was used per 1.0 × 10^6^ cells for each electroporation reaction in total volume of 25 µL. A promiscuous IDT crRNA against MS6 (5′-GGGTGATCAGACCCAACAGCAGG-3’) was used as off-target positive-control. Electroporated cells were cultured for an additional 6 days, after which genomic DNA (gDNA) was extracted from fresh cell pellets (1.0 × 10^7^ cells each) and shipped to IDT for library preparation, sequencing, and primary analysis.

UNCOVERseq library preparation consisted of enzymatic DNA fragmentation, P5 adapter ligation, dsODN- and adapter-specific RNase H-dependent PCR (rhPCR) enrichment, and final library amplification via P7 indexing PCR. The tag forward and reverse primer sequences were as follows: 5’-CATAGCGGTATTACGCGAGATTACGATAGCCGGACGAATGTCGGTCGT-3’ and 5’-CATAGCGGTATTACGCGAGATTACGAACATTCGTCCGGCTACCTACGCC-3’ respectively. The P5 adapter and P7 primer sequences were 5’-AATGATACGGCGACCACCGA-3’. and 5’-CAAGCAGAAGACGGCATACGAGAT-3’ respectively. To quantify dsODN integration at the on-target loci, amplicon sequencing libraries were prepared by IDT using the rhAmpSeq^TM^ method. All libraries were sequenced on Illumina sequencing platforms using 2 × 150 bp paired-end sequencing.

### Analysis of off- and on-target gene-editing signatures via UNCOVERseq

On-target editing and dsODN tag integration frequencies for quality control were quantified from NGS data using rhAmpSeq^TM^ CRISPR Analysis Tool (IDT). Significant off-target sites in the MS6 positive-control samples were confirmed by grouping indels by genomic location and fitting counts to a negative binomial model with a Wald test per location bin (p < 0.05). For UNCOVERseq analysis, tag sequences were identified and trimmed, reads were aligned to the human reference genome (GRCh38/hg38), and unique molecular identifier (UMI) consensus reads were generated. Statistically significant empirical off-target sites were identified by comparing individual treated samples against pooled controls using a hypergeometric test with multiple-testing correction (FDR < 0.05), requiring read support on both sides of the cleavage site. Off-target UMI abundance relative to the on-target site was calculated as: % On-target UMI = (UMI count (off-target) / UMI count (on-target) * 100.

Deletions and insertions were classified as characteristic of either non-homologous end joining (NHEJ) or microhomology-mediated end joining (MMEJ), and their frequencies were calculated for each target site. Circos plots were generated from off-target analysis BAM files using the Digenome-seq web tool CRISPR RGEN tools (http://www.rgenome.net/digenome-js/#). Standard filtering criteria were used for the analysis.

To generate cut-site distance plots, dsODN-adjacent genomic flanks were extracted from paired-end FASTQ files using a custom iGUIDE/GUIDE-seq-inspired pipeline with a 24-bp dsODN anchor and a minimum flank length of 25 bp. Extracted flanks were aligned to the hg38 primary reference assembly, filtered, and plotted by distance from the cleavage site with strand orientation (positive and negative). *B2M* and *CIITA* were analyzed using alignments with mapping quality (MAPQ) ≥ 20, whereas *TRBC* was analyzed using a TRBC1/TRBC2-aware branch that permitted both TRBC-compatible genomic copies and retained multimapping-compatible alignments. Redundant events were deduplicated to one representative event per sample, gene, original read name, and absolute distance from the cleavage site; bins containing fewer than three events were excluded. Matched percentages were calculated as matched, pileup-supported events within the on-target window divided by all genome-wide matched, pileup-supported events for the same crRNA, using a 100-bp target-sequence search window and allowing up to six mismatches. The default on-target and display window was ±100 bp, with ±250 bp evaluated separately as an extended-window sensitivity analysis.

### PBMCs derived *in vitro* HVG assay

#### Host effector T lymphocyte priming and gene-edited target cell development

This assay has been adapted from previous studies.^30,36^ For obtaining stimulator cells, pooled PBMCs from multiple healthy donors were resuspended in complete medium (RPMI 1640 supplemented with 10% heat-inactivated FBS) and seeded into 6-well plates at 1.0 × 10^7^ cells/well. To generate stimulator feeder pools, plates were X-ray-irradiated at 40 Gy. Unmatched effector T cells (responder) T were isolated from an independent healthy donor using Pan T-cell isolation kit®, and 1.0 × 10^6^ isolated T cells were added per well to establish a 10:1 stimulator-to-responder priming ratio. Autologous controls were set up using irradiated, donor-matched PBMCs. Priming cultures were maintained for 10 days, with media exchanged by pelleting non-adherent cells and resuspending them in fresh complete medium. In parallel, separate pooled PBMCs aliquot was used to isolate T cells for gene editing to generate allogeneic target cells; both unedited and edited target populations were cultured under identical conditions for 10 days.

#### Mixed lymphocyte reaction and ELISpot formation

On day 11, unedited and edited target T cells (stimulators) were adjusted to 1.0 × 10^6^ cells/mL in complete medium and seeded into 96-well round-bottom plates. Target cells were irradiated at 40 Gy to prevent stimulator proliferation and mitigate reverse alloreactivity. Primed host effector T cells (responders) were added at 1.0 × 10^6^ cells/mL to achieve a 1:1 stimulator-to-responder ratio. Co-culture master plates were incubated for 48 hours. For functional evaluation, 50 µL aliquots from co-culture master plate were transferred to pre-equilibrated 96-well ELISpot/FluoroSpot plates containing 150 µL of cytokine-free complete medium per well. Plates were incubated undisturbed for 24 hours and developed using an IFN-γ fluorescent detection kit according to the manufacturer’s instructions (Mabtech).

### Flow cytometry

Validation of edited cell phenotypes was performed on a BD LSRFortessa™ flow cytometer using fluorochrome-conjugated antibodies against CD3 (BV605), TCRα/β (PE), β_2_M (BUV395), and HLA-D(R/Q/P) (FITC), alongside anti-G4S (Alexa Fluor 647) or anti-tEGFR (APC) to detect CAR expression. For *ex vivo* splenocyte evaluations, the staining panel comprised BUV395-CD45, BV605-CD3, PE-TCRα/β, SYTOX™ Blue (for viability exclusion), and CAR-detection reagents (APC-G4S or APC-tEGFR). Viable cell populations were gated prior to event acquisition, and subsequent cytometric analysis was performed using FlowJo software (v10).

### In vivo studies

#### In vivo tumor challenge studies

NSG mice (8-10 weeks of age) received an intravenous injection of 0.25 × 10⁶ WT-Nalm-6 cells on day 1 to establish systemic leukemia. On day 4, baseline tumor burden was quantified via bioluminescence imaging on a Revvity IVIS® imaging system, followed by randomization. On day 5 after tumor challenge, mice were treated with a single intravenous bolus of 50 × 10⁶ gene-edited T cells. Leukemic progression was monitored longitudinally on a weekly basis, while body weight was documented twice weekly alongside routine clinical scoring for GVHD and disease-related morbidity.

#### In vivo tumor rechallenge studies

NSG mice that were previously challenged and undergoing CAR T treatments were rechallenged with 0.25 × 10^6^ of WT-Nalm-6 cells on day 95. Additional mice were recruited as tumor rechallenge controls.

### In vitro function testing (Direct killing assay and Granzyme B ELISA)

#### Direct killing assay

Effector T cells and GFP-expressing target cells were co-cultured at an E:T ratio of 10:1 for 24 hours or 4:1 for 72 hours as previously described.^45^ Antigen-specific cytolytic activity was quantified by the loss of viable GFP+ target cells.

#### Granzyme B ELISA

As previously described, cells were co-cultured at an E:T ratio of 4:1 in cytokine-free complete medium for 72 hours before collecting supernatants.^46^

### Statistical analysis

All statistical evaluations were performed using GraphPad Prism-V10. Animal survival kinetics were determined using the Kaplan-Meier method and compared via log-rank (Mantel-Cox) test. Differences between experimental groups across at least three independent biological replicates were assessed using a two-tailed, paired Student’s T-test. Levels of statistical significance are denoted as follows: \**P < 0.05*, \*\**P* < 0.01, \*\*\**P* < 0.001, \*\*\*\**P* < 0.0001, and ns for non-significant differences (*P* > 0.05).

## Data availability statement

Data was generated by the authors and included in the article.

## Acknowledgments

We would like to acknowledge the funding support provided to H.Q., including the Florida Health Grant (MOG07, SB2500), the Mayo Clinic Florida CAR-T Manufacturing Program Fund and the 2025 Florida Casey DeSantis Cancer Research Program. Y.L. is supported by the Florida Cancer Innovation Fund (26C33) and the Georg Haub Family Career Development Award (FP00149890). M.A.K.-D. and T.H are supported by the 2026-27 Florida Casey DeSantis Cancer Research Program (93758010). We recognize Mayo Clinic-Florida’s Histology core, Cytometry and Cell Imaging Core (CCIC) for their support and resource sharing. We also thank the Department of Comparative Medicine at Mayo Clinic in Florida for the care and use of animals in this study. We appreciate the analytical support provided by Integrated DNA Technologies (IDT) team: Dr. Gavin L. Kurgan, Morgan Sturgeon, and Dr. Ashley Jacobi.

## Author contributions

H.Q. and T.H. created the study concept and designed the studies. Y.L. supervised experiments and helped with manuscript preparation. M.A.K.-D. provided critical feedback and helped shape the research and analysis. T.H., Y.Q., S.G. and B.Z. performed experiments and conducted data analysis. Ying L. assisted with structural variant analysis. T.H., Y.L. and H.Q. wrote the manuscript and prepared figures. M.I., H.M., T.B., J.C. and M.A.K.-D. collaborated in the writing, editing and reviewing of the manuscript.

## Declaration of generative AI and AI-assisted technologies in the writing process

The author(s) verify and take full responsibility for the use of generative AI in preparation of this manuscript. During preparation of this manuscript, the authors used multiple generative AI tools such as ChatGPT 5 (OpenAI) and Gemini (Google) for English-language editing, including grammar and phrasing. No experimental datasets were generated or altered by the tools. All scientific content, interpretation and conclusions were developed and verified by the authors.

