## Supplemental figures and tables for "Precise multiplex genome editing and master cell banking for the generation of allogeneic CAR T-cell therapies"

### Supplemental figures and legends

**A**

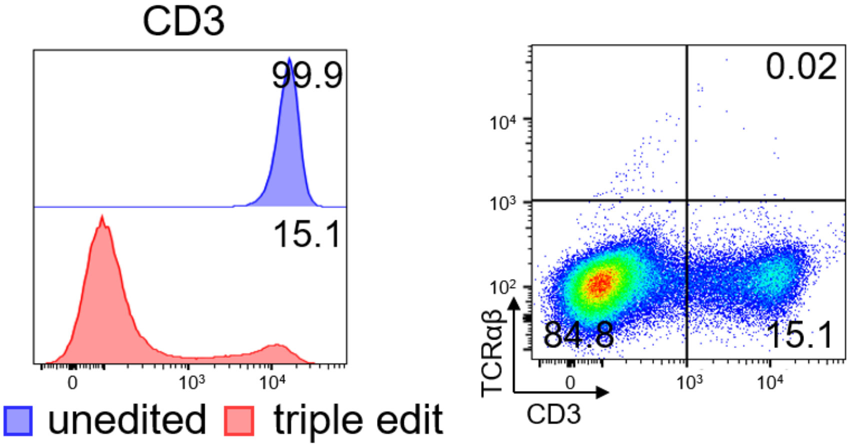


**B**

GCCCTATCCTGGGTCCACTCG

| target sequence | target | type | gene | observed in no. of replicates | avg. UMI (%) |
| --- | --- | --- | --- | --- | --- |
| GCCCTATCCTGGGTCCACTCG | on | exon | TRBC2 | 3 | 100 |
| GCCCTATCCTGGGTCCACTCG | on | exon | TRBC1 | 3 | 50 |
| GCCCTA__CTCGGGCCATCGG | off | exon | CIITA | 1 | 0.3 |

**C**

| donor # | chr # | location | off-target type | gene name |
| --- | --- | --- | --- | --- |
| 1 | 5 | 42621149 | intron | GHR |
| 1 | 21 | 33247133 | intron | IFNAR2-IL10-RB |
| 1 | 22 | 19124569 | intergenic | - |
| 3 | 1 | 160677140 | intergenic | - |
| 3 | 13 | 18212010 | intron | lnc FAM230C |

**D**

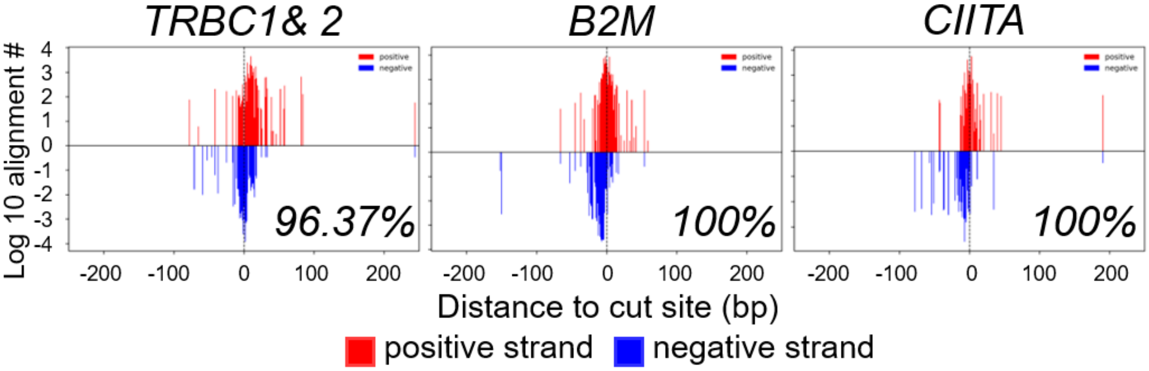


**Figure S1: Off-target cleavage characterization and on-target cleavage validation of AsCas12a Ultra-enabled gene editing.**

(A) Representative flow cytometry histogram showing residual surface CD3 expression in primary human T cells following *TRBC, B2M,* and *CIITA* multiplex editing relative to unedited T cells. Matching representative flow cytometry dot plot showing TCRαβ, and CD3 expression. Cells were gated on viable singlets. Numbers indicate the percentage of cells positive for each marker.

(B) Sequence alignment between the on-target *TRBC1/2* loci and putative exonic off-target site identified within *CIITA*. Mismatched nucleotides (n = 6, corresponding to a Levenshtein distance of 6) are highlighted. This off-target event was detected at low frequency in one of three biological replicates (0.3% UMI abundance).

(C) Intronic and intergenic off-target candidates identified by genome-wide analysis across donors (n = 3). No recurrent exonic off-target mutations were detected across independent biological replicates.

(D) On-target cleavage distribution and read-pileup symmetry plots for TRBC1/2, B2M, and CIITA crRNAs. The x-axis indicates distance (bp) relative to the predicted cleavage junction; the y-axis indicates log10-transformed aligned cleavage counts on the positive (red) and negative (blue) DNA strands. Values at bottom right reflect the percentage of total reads mapped within a ±200bp window of the cleavage site.

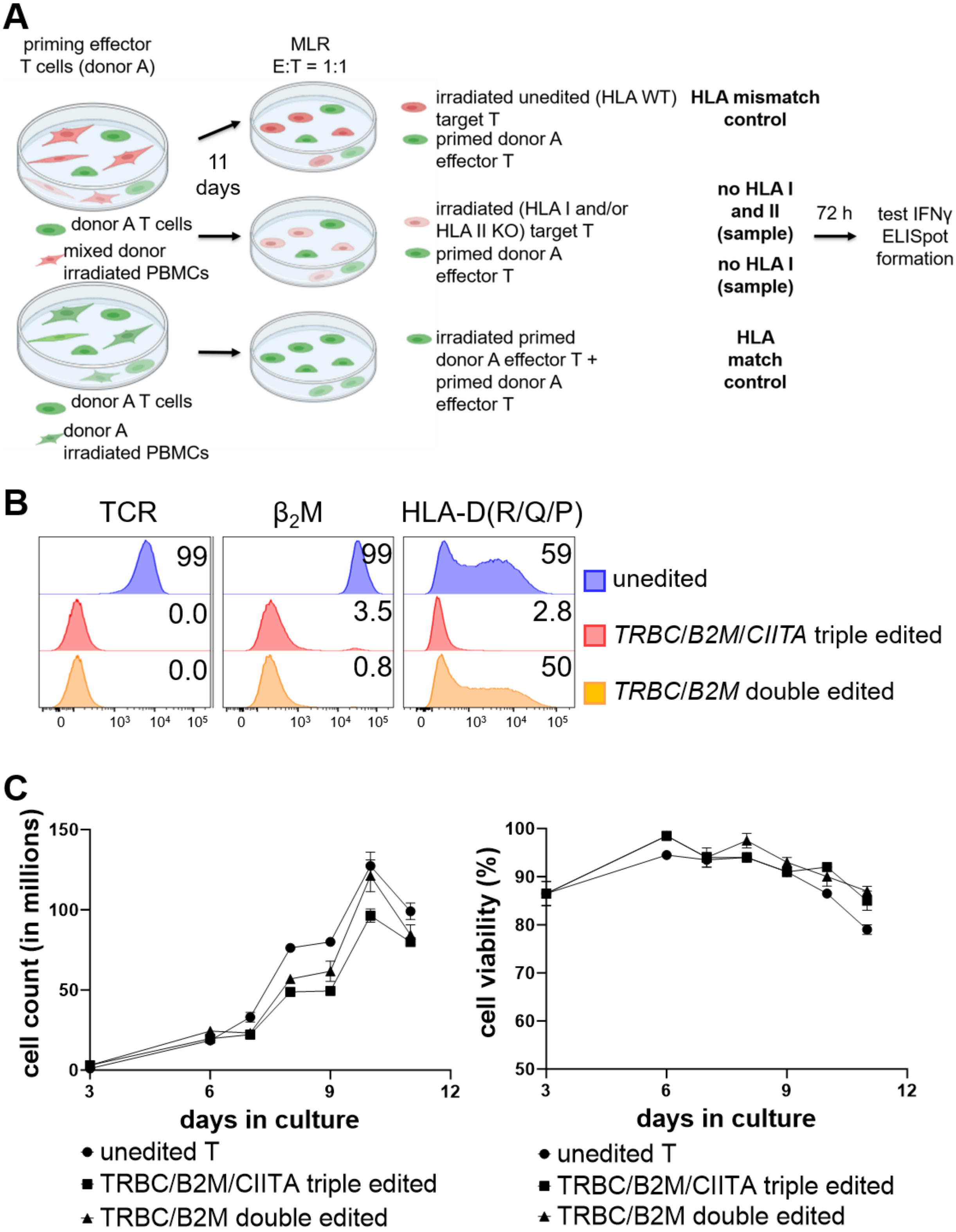



**Figure S2: Experimental workflow and phenotypic characterization of allogeneic stimulator cells for in vitro immunogenicity profiling.**

(A) Schematic of the Mixed lymphocyte reaction (MLR) and IFN-γ ELISpot co-culture assay. Primary human T cells (Donor A) were primed for 11 days against irradiated, pooled allogeneic PBMCs. Primed effectors were subsequently co-cultured at an effector-to-target (E:T) ratio of 1:1 with irradiated target T cells. Target cells included unedited (HLA-mismatched control), *TRBC*/*B2M*/*CIITA* triple-edited ($\text{HLA-I}^-/\text{II}^-$), *TRBC*/*B2M* double-edited ($\text{HLA-I}^-$), and donor-matched irradiated autologous T cells (negative control). Diagram created with *BioRender.com*.

(B) Flow cytometry histograms verifying target cell surface phenotypes immediately prior to co-culture, confirming selective loss of TCRαβ , $\beta_2$M, and HLA-D(R/Q/P) across unedited, triple-edited, and double-edited T cells. Numbers represent percentage of positively stained cells within the viable gate.

(C) XY plots comparing growth (left) and viability (right) of edited T cells (n = 2).

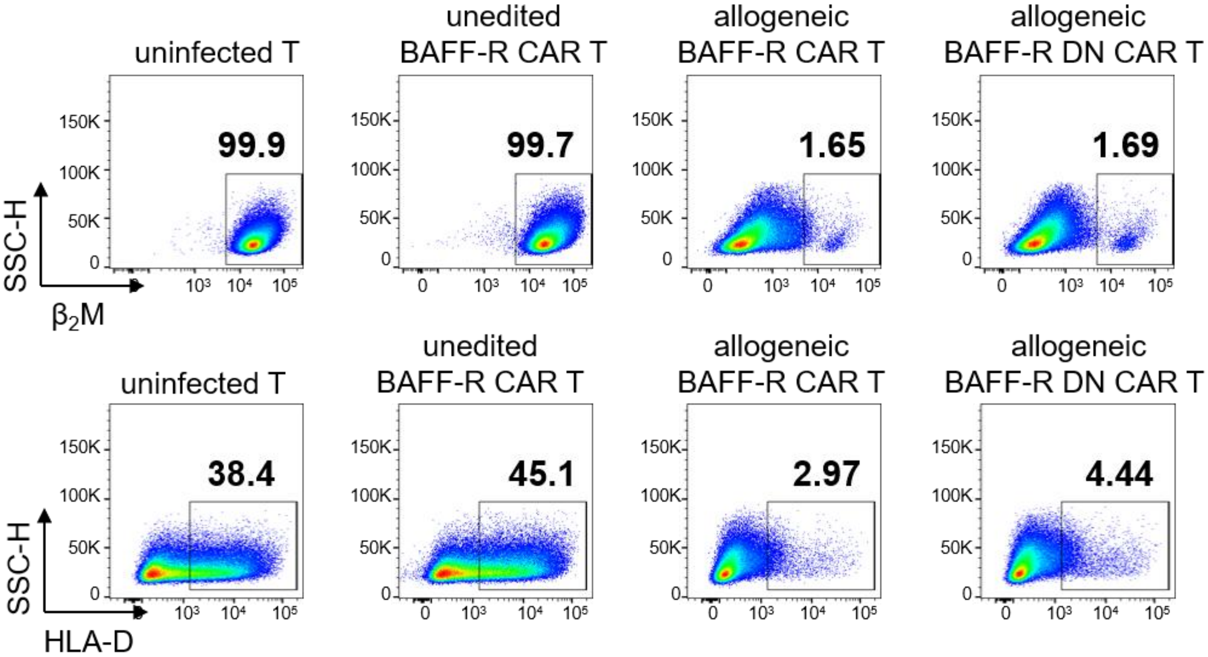



**Figure S3: Immunophenotype of multiplex-edited allogeneic CAR T cells.**

Representative flow cytometric analysis of $\beta_2$M (top) and HLA-D(R/Q/P) (bottom) expression in the two multiplex-edited allogeneic BAFF-R CAR T-cell products. Uninfected T cells and unedited BAFF-R CAR T cells served as controls.

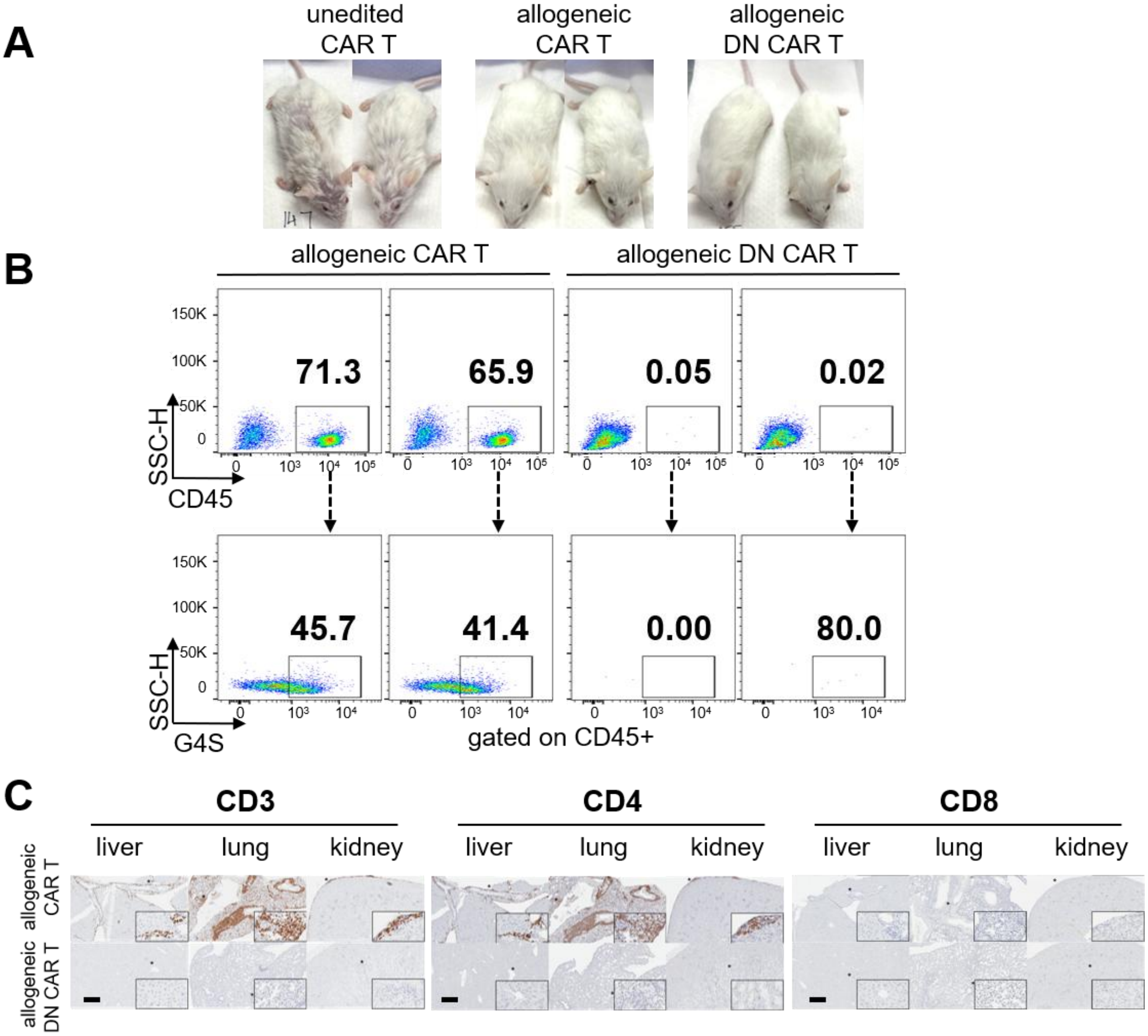


**Figure S4: Splenic persistence and tissue biodistribution of CD3-positive fraction in allogeneic CAR T therapy.**

(A) Representative images showing the appearance of mice at their respective experimental endpoints, with overt signs consistent with graft-versus-host disease (GVHD) in the unedited CAR T-cell group and no overt signs of GVHD in the two allogeneic CAR T-cell groups. Two representative mice are shown per group.

(B) Representative flow cytometric analysis of CAR expression in splenocytes harvested from long-term surviving mice at study completion (day 187). CAR expression was assessed by G4S staining within the human CD45-positive population. Two representative mice from each group of seven are shown.

(C) Representative immunohistochemical (IHC) staining for CD3, CD4, and CD8 in liver, lung, and kidney tissues collected at study termination (n = 7 mice per group). Brown staining indicates positivity for the respective markers. Upper panels show images at 10× magnification; lower inset panels show the asterisk-marked regions at 20× magnification. Scale bars, 300 μm.

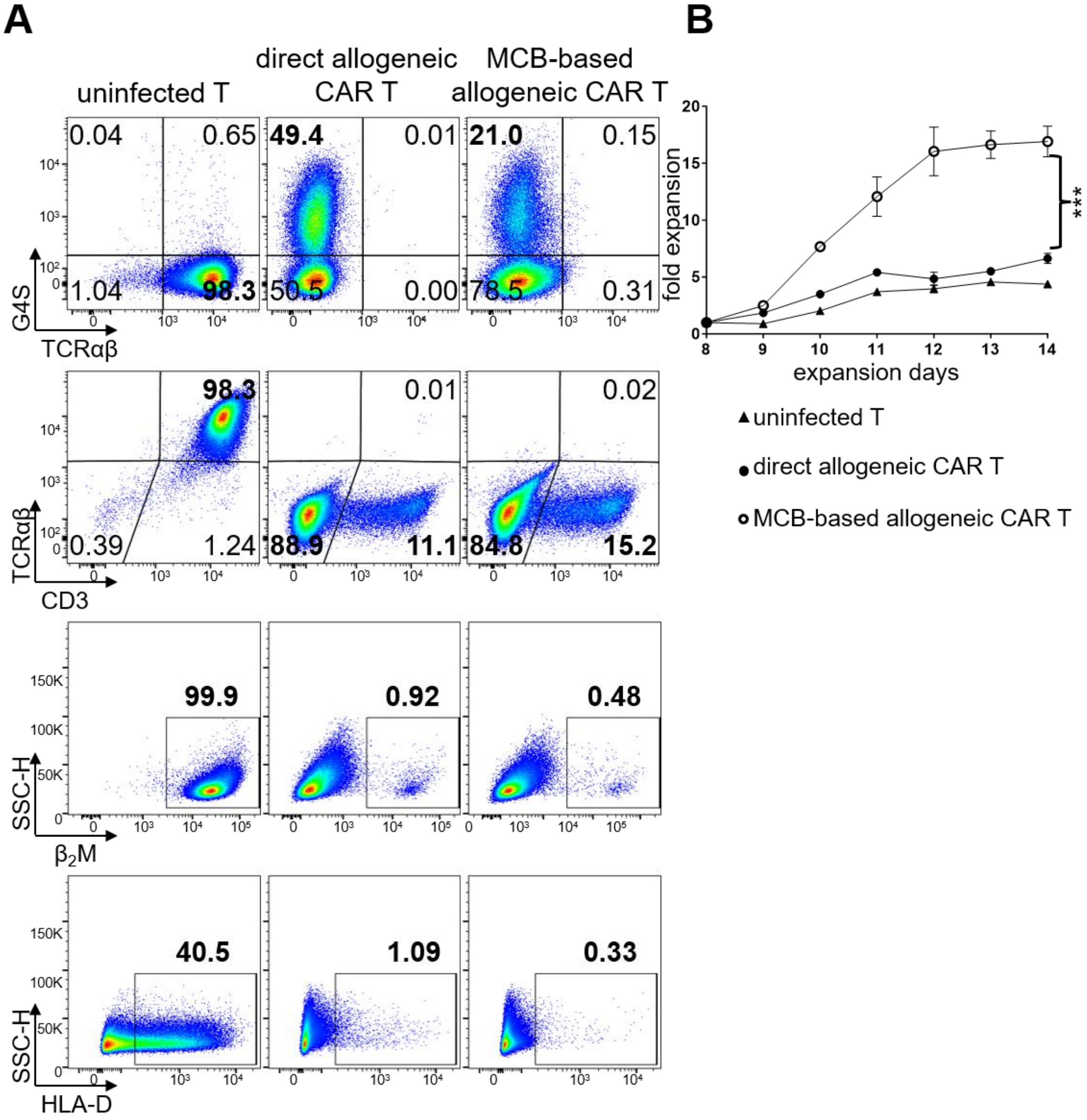


**Figure S5: Immunophenotype and proliferation of MCB-based allogeneic CAR T cells.**

(A) Representative flow cytometry plots comparing G4S, TCRαβ, CD3, $β_2M$ and HLA-D(R/Q/P) expression in MCB-based allogeneic CAR T cells. Uninfected T cells and directly manufactured serve as controls. Numbers indicate the percentages of events within the indicated gates or quadrants. (B) Fold expansion of MCB-based allogeneic CAR T cells over the indicated culture period. uninfected T cells and directly manufactured serve as controls (n = 2). MCB-based CAR T cells exhibited significantly greater expansion than both control groups ***$P < 0.001$.

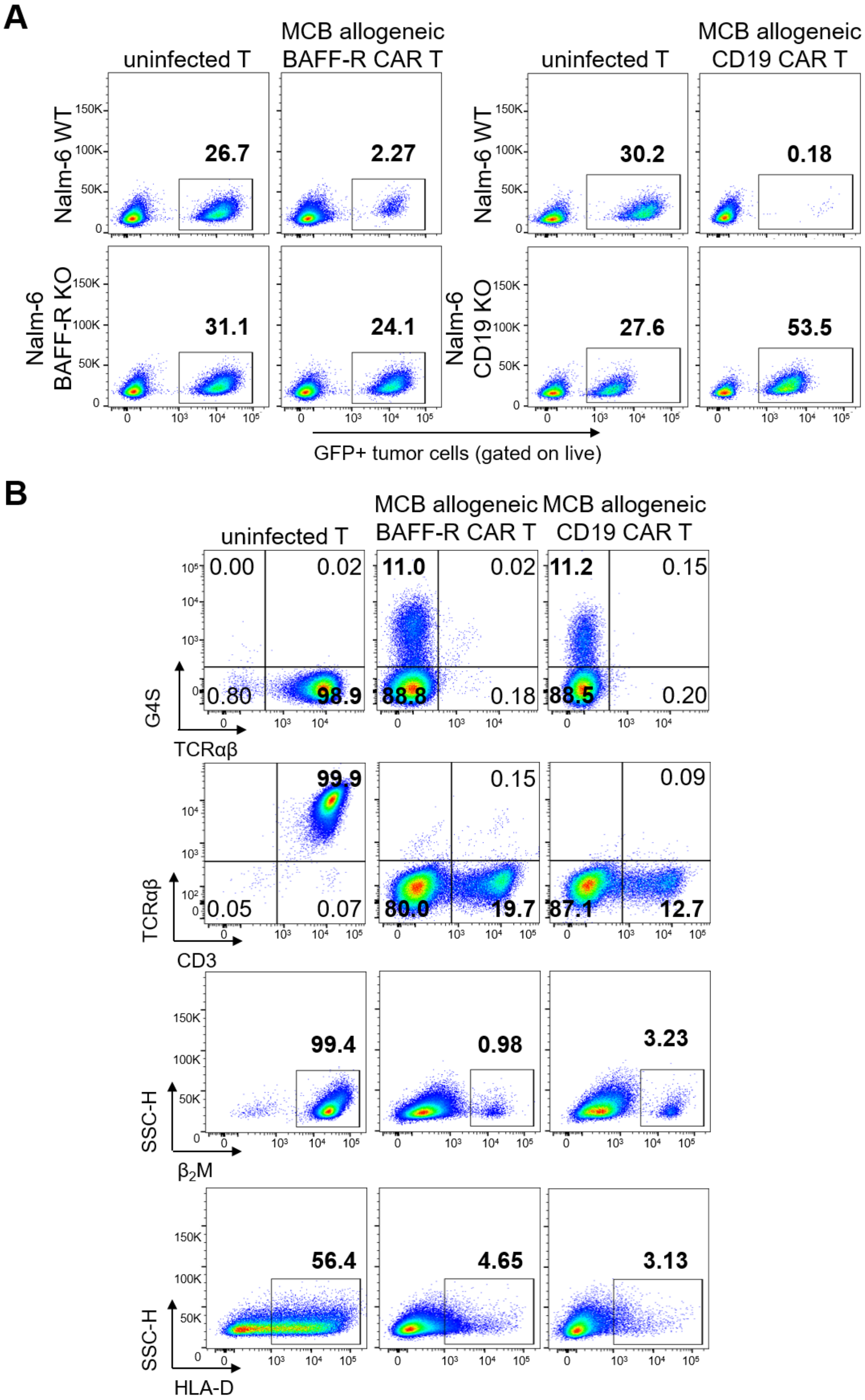


**Figure S6: Antitumor activity and Immunophenotype of multiple MCB-based allogeneic CAR T cells.**

(A) The direct killing assay showing percent cytotoxicity of MCB-based BAFF-R and CD19 targeting CAR T cells against Nalm-6-GFP cell model. The uninfected T cells and the antigen KO Nalm-6 target cells served as negative controls. Data are representative of two independent experiments. (B) Flow cytometry dot plots showing potency (G4S) and identity (TCR, CD3, $\beta_2$M, and HLA-D(R/Q/P) expression of BAFF-R and CD19 CAR T using master cell bank.

**Table S1:** List of key material resources.

| REAGENT OR RESOURCE | SOURCE | IDENTIFIER |
| --- | --- | --- |
| **Antibodies** | | |
| anti-human CD3ε clone UCHT1 BV605 | Biolegend | 300459 |
| anti-human TCR α/β clone IP26 APC/PE | Biolegend | 306718/306717 |
| SYTOX™ Blue Dead Cell Stain | Invitrogen | S34857 |
| anti-human EGFR AY13 clone APC | Biolegend | 352906 |
| anti-human CD45 clone HI30 BUV395 | Waters Biosciences | 563792 |
| anti-human $\beta_2$M clone S19.8 BUV395 | Waters Biosciences | 745601 |
| anti-human HLA-DR/DQ/DP clone Tu39 FITC | Biolegend | 361706 |
| anti-rabbit G4S linker clone E7O2V APC | Cell Signaling Technology | 68718S |
| **Cell lines and primary cells** | | |
| Nalm-6 luc-GFP (WT, KO CD19, KO BAFF-R) | [49] | - |
| PBMC cells from healthy donor | from clinic | - |
| Packaged Lentivirus (>4X 10^8 MOI= 3) | in house | - |
| **Critical commercial assays/ kits** | | |
| human pan T-cell isolation kit | Miltenyi Biotec | 130-096-535 |
| EasySep™ human TCR alpha/beta depletion kit | Stemcell | 17847 |
| QIAamp DNA mini kit | Qiagen | 51304 |
| Fluorospot Plus: Human IFN-γ | Mabtech | FSP-01B-2 |
| **Reagents** | | |
| X-VIVO™ 15 media | Lonza | 04-418Q |
| Head-inactivated human male AB plasma | Sigma-Aldrich | H3667 |
| Dynabeads Human T-Activator CD3/CD28 | Gibco | 11131D |
| anti-CD14 MicroBeads® | Miltenyi Biotec | 130-050-201 |
| anti-CD127 MicroBeads® | Miltenyi Biotec | 130-094-945 |
| CRISPR crRNAs | IDT | made-to-order |
| Alt-R™ A.s.Cas12a/Cpf1 Ultra nuclease | IDT | 10001273 |
| Alt-R® Cpf1 Electroporation Enhancer | IDT | 1076301 |

| | | |
|---|---|---|
| Nuclease-free 1X IDTE solution | IDT | 11-05-01-13 |
| P3 primary cell 4D 96-well nucleofector kit S | Lonza | PBP3-00675 |
| RPMI-1640® medium | ATCC | 30-2001 |
| Iscove's Modified Dulbecco's Medium (IMDM) | ATCC | 30-2005 |
| Fetal bovine serum (FBS) | Thermo Fisher Scientific | 16140071 |
| PBS-1X | Fisher | MT21040CV |
| Ficol-Paque™ | Cytiva | 45-001-751 |
| ACK lysis buffer | Gibco | A1049201 |
| MACS® LS columns | Miltenyi Biotec | 130-042-401 |
| MACS® LD columns | Miltenyi Biotec | 130-042-901 |
| Heparin tubes | Sarstedt | 20.1345.100 |
